# DDX21 Regulates Cardiovascular Development and Cell Proliferation: Implications of YAP1 and EZH2-Associated Mechanisms

**DOI:** 10.64898/2026.12.08.772332

**Authors:** Lihua Pan, Zirui Zhu, Fei Luo, Nestor Ishimwe, Ajay Kumar, Orazio J. Slivano, Hong Wang, Peiheng Gan, Xiaochun Long, Wei Zhang

**Author notes:** Correspondence: Wei Zhang.

## Abstract

Cardiomyocyte proliferation is essential for cardiac morphogenesis, but its molecular regulation remains incompletely understood. DEAD-box RNA helicase 21 (DDX21) regulates RNA metabolism and transcription, yet its role in cardiovascular development is unclear. Here, we investigate DDX21 using *SM22α*-lineage conditional knockout (cKO) mice and cultured human cardiovascular cells. Mouse DDX21 cKO causes ventricular hypoplasia, aortic wall thinning, and perinatal lethality. Vascular smooth muscle cell (VSMC)-restricted deletion causes no overt developmental abnormalities, suggesting that cardiac defects predominantly contribute to lethality. In human induced pluripotent stem cell-derived cardiomyocytes (iPSC-CMs) and VSMCs, DDX21 depletion suppresses cell cycle programs and proliferation. Notably, YAP1 expression decreases in iPSC-CMs but not in VSMCs. Single-cell transcriptomic analysis in iPSC-CMs reveals *DDX21*-*YAP1* co-expression enrichment in right ventricular-like CMs and reduced expression of both in hypoplastic right heart syndrome. DDX21 deficiency increases the repressive histone modification H3K27me3 in vivo and in vitro without altering EZH2 protein abundance. The EZH2 inhibitor GSK126 attenuates H3K27me3 accumulation and restores proliferation in DDX21-depleted CMs. These findings identify DDX21 as an important regulator of cardiovascular development and proliferation. They also implicate YAP1 and EZH2-associated epigenetic mechanisms in the regulatory function of DDX21.

## 1. Introduction

Congenital heart disease (CHD) is the most common form of birth defect and encompasses a broad spectrum of structural abnormalities arising from disrupted cardiac development. Formation of the ventricular myocardium requires tightly coordinated cardiomyocyte (CM) proliferation, differentiation, and maturation during embryogenesis. Emerging evidence implicates dysregulated CM proliferation and cell cycle progression in CHD. In hypoplastic right heart syndrome (HRHS), underdevelopment of right-sided cardiac structures is a defined feature. Pulmonary atresia with intact ventricular septum (PA-IVS) is one condition associated with HRHS. Patient-derived induced pluripotent stem cell cardiomyocytes (iPSC-CMs) from HRHS-associated PA-IVS patient exhibit impaired differentiation and proliferation.^1^ Similarly, iPSC-CMs derived from patients with hypoplastic left heart syndrome (HLHS) show suppression of cell cycle pathways.^2^ Conversely, cardiomyocytes derived from pediatric patients with Noonan syndrome-associated cardiomyopathy exhibit increased expression of cell cycle genes and excessive proliferation.^3^ Together, these findings indicate that precisely controlled CM proliferation is critical for normal cardiac development and disordered proliferation can contribute to CHD.

Tight regulation of proliferation is also fundamental to vascular smooth muscle cells (VSMCs). VSMCs undergo extensive proliferation during cardiovascular development but become quiescent and contractile after maturation. Nevertheless, mature VSMCs retain remarkable phenotypic plasticity and can re-enter the cell cycle in response to vascular injury and disease, contributing to pathological vascular remodeling and occlusive vascular diseases.^4–6^ Thus, proliferative capacity is a fundamental property of cardiovascular muscle cells and is deployed in distinct developmental and pathological contexts. Both CMs and VSMCs require coordinated regulation of cellular machinery supporting growth and cell cycle progression.^7–10^ However, whether common molecular regulators coordinate proliferation across these two cell types remains incompletely understood.

Our initial analysis of transcriptomic datasets reveals a positive association between CM/VSMC proliferative states and expression of DExD-box helicase 21 (*DDX21*). *DDX21* is a highly conserved gene, and its protein product is an RNA-binding protein. DDX21 protein plays multiple roles in RNA metabolism and regulates transcriptional regulation.^11–14^ *DDX21* has also been implicated in cell proliferation and regulation of cell cycle associated gene programs, although the underlying mechanism is cell type- and context-dependent.^12,15–18^ Despite its fundamental cellular and developmental functions, the role of *DDX21* in CM/VSMC proliferation and cardiovascular development remains unknown.

In the present study, we investigated the role of *DDX21* in CM and VSMC proliferation and embryonic heart development. We found that *DDX21* expression was associated with proliferative states of CMs and VSMCs across distinct biological contexts. Conditional deletion of Ddx21 using SM22α/Tagln-Cre, which is active in the embryonic myocardium and smooth muscle lineage, resulted in progressive cardiovascular abnormalities, ventricular underdevelopment and perinatal lethality. Transcriptomic analyses following DDX21 depletion in proliferative iPSC-CMs and VSMCs independently identified cell cycle and mitotic programs among the most profoundly suppressed pathways. In CMs but not in VSMCs, *DDX21* loss reduced *YAP1* transcription. These findings establish *DDX21* as an important regulator of CMs and VSMCs proliferation and uncover a *DDX21*-*YAP1* regulatory axis in cardiomyocytes linking *DDX21*-dependent proliferation to ventricular morphogenesis.

## 2. Results

### 2.1 *DDX21* expression is associated with proliferative states in cardiomyocytes and vascular smooth muscle cells

To investigate the potential relationship between *DDX21* and cardiovascular muscle cell proliferation, we first examined *DDX21* expression across independent transcriptomic datasets representing distinct states of cardiomyocyte (CM) proliferative activity. We analyzed bulk RNA-sequencing data (GSE233349) from induced pluripotent stem cell (iPSC)-derived CMs generated from patients with HRHS-associated pulmonary atresia with intact ventricular septum (PA-IVS), the congenital heart disease characterized by right ventricular hypoplasia and impaired CM proliferation. Consistent with the reported reduction in cell cycle activity, *DDX21* expression was decreased in PA-IVS iPSC-CMs, accompanied by reduced expression of the proliferation markers *PCNA* and *MKI67* (**Figure 1A**).

**Figure 1.**
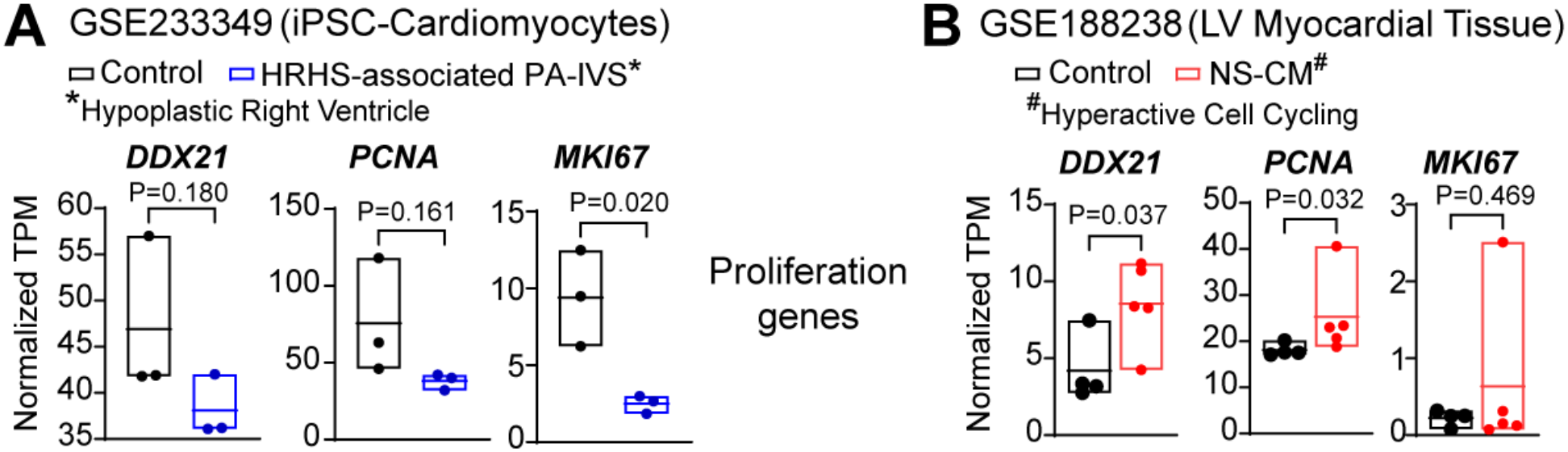
Positive association between *DDX21* level and cell proliferation in congenital heart diseases. (A) Expression level of indicated genes from bulk RNA-seq in human iPSC-derived cardiomyocytes, from either control individuals or PA-IVS patients. (B) Expression level of indicated genes from bulk RNA-seq in left ventricular tissue from control individuals or NS-CM patients.

We next examined RNA-sequencing data (GSE188238) from patients with Noonan syndrome-associated hypertrophic cardiomyopathy (NS-CM), in which an increased cell cycling activity of CM has been reported.^3^ Gene set enrichment analysis demonstrated significant enrichment of cell cycle pathways in NS-CM samples. In contrast with the reduced expression observed in PA-IVS, *DDX21* expression was markedly increased in NS-CM, together with increased expression of *PCNA* and *MKI67* (**Figure 1B**). Thus, across two distinct human cardiac disease settings characterized by opposing changes in proliferative activity, *DDX21* expression changes concordantly with proliferative and cell cycle activity.

To determine whether this relationship also extends to regenerative CM proliferation, we analyzed a published single-nucleus RNA-sequencing dataset from neonatal mouse hearts following myocardial infarction (MI) (**Figure S1Ai**). Neonatal mice retain a transient capacity for cardiac regeneration, during which CMs can re-enter the cell cycle in response to injury. On postnatal day 4, which is three days after MI, *Ddx21* expression was significantly increased in CMs from infarcted hearts compared with sham controls (**Figure S1Aii**). Further subclustering identified a proliferative CM population in MI group, which exhibited a substantially higher *Ddx21* expression (**Figure S1Aiii**). This supports a close association between *Ddx21* level and CM proliferation after MI.

We next asked whether the association between *DDX21* expression and proliferation also applies to VSMCs. We examined *DDX21* expression using our established ex vivo model of proliferative vascular remodeling,^6^ in which human saphenous vein or mammalian artery segments are cultured under serum-rich conditions to induce VSMC proliferation and vascular remodeling. Consistently, *DDX21* expression was significantly increased at both the mRNA and protein levels (**Figure S1B**) in the cultured vessels in which proliferative VSMCs predominated.

Together, these observations revealed a consistent association between *DDX21* expression and proliferative states in CM/VSMC, in either developmental or disease contexts. Given the importance of CM proliferation during cardiac morphogenesis, we next examined the temporal and cell type-specific expression of *DDX21* during cardiac development.

### 2.2 Single-cell analysis links reduced *DDX21* expression to impaired cardiomyocyte proliferation and right ventricular development in HRHS-associated PA-IVS

To further define the relationship between *DDX21* expression and cardiomyocyte development at single-cell resolution, we re-analyzed the single-cell RNA-sequencing dataset (GSE223414) generated in the PA-IVS study examined in Figure 1. The dataset comprises iPSC-derived cardiac cells from patients with severe HRHS-associated PA-IVS and unaffected controls collected at four stages of cardiac differentiation (days 5, 10, 14, and 30). The original study identified impaired proliferation in HRHS-associated PA-IVS cells together with a marked reduction in second heart field (SHF) progenitors at the developmental stage of day 10.^1^

Re-analysis of this dataset revealed distinct transcriptomic distributions between HRHS-associated PA-IVS cells and control cells by uniform manifold approximation and projection (UMAP) (**Figure S2A**). Using the cell type annotations established in the original study, 12 cardiac cell populations were identified and shown on 2D UMAP (**Figure S2B**). The distribution of these populations across differentiation stages reflected the expected developmental progression, with cardiac mesoderm predominating at day 5, first heart field (FHF) and SHF progenitors at day 10, early cardiomyocytes at day 14, and ventricular-like cardiomyocytes emerging by day 30 (**Figure S2C**). Cell cycle analysis revealed the most prominent difference between PA-IVS-1v and control cells on day 10, characterized by an increased proportion of disease cells in G1 phase and a corresponding reduction in actively cycling cells in S and G2M phases (**Figure 2A**).

**Figure 2.**
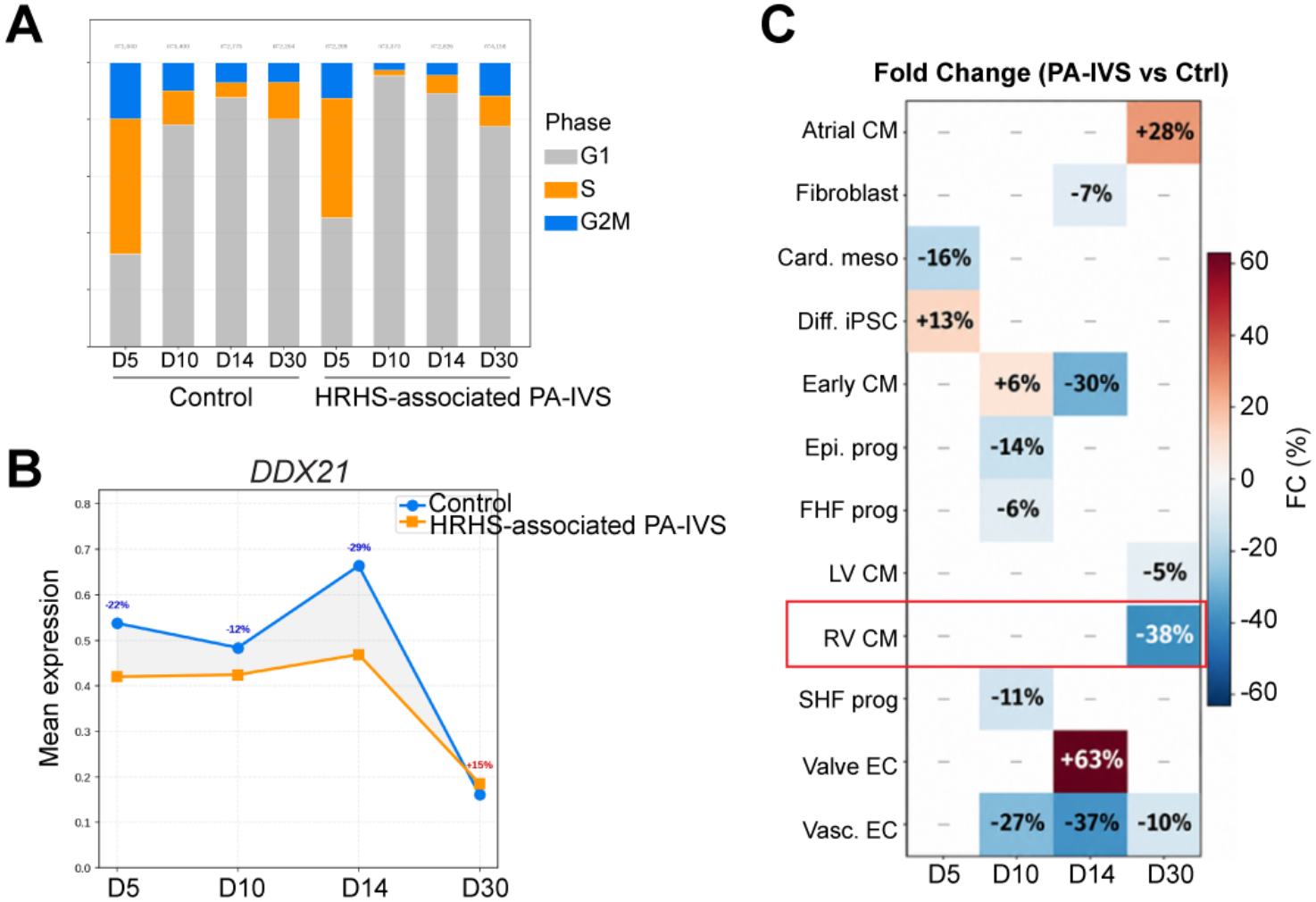
*DDX21* expression in HRHS-associated iPSC Cardiac Differentiation (GSE223414). (A) Cell cycle distribution by conditions and stages. (B) Mean *DDX21* expression at 4 stages in control or HRHS-associated PA-IVS. (C) Fold changes of *DDX21* expression in PA-IVS-1v vs. Control across all cell types at different stages.

Consistent with the bulk transcriptomic analysis in Figure 1, mean *DDX21* expression was reduced in HRHS-associated PA-IVS cells compared with controls (**Figure 2B**) across differentiation stages. Mapping *DDX21* expression across disease status and differentiation stages further revealed dynamic and cell population-dependent expression patterns (**Figure S2D**). We therefore quantified the fold changes of *DDX21* expression within each cell type at each stage. The reduction became particularly prominent in early CMs at day 14, and the largest decrease was found in right ventricular (RV) CM-like cells at day 30, by approximately 38% compared with controls (**Figure 2C**). Thus, single-cell analysis not only confirmed the reduction in *DDX21* detected by bulk RNA sequencing but further localized this alteration to specific developmental cell states, including the right ventricular-like cardiomyocyte population relevant to the predominant anatomical defect in HRHS-associated PA-IVS.

### 2.3 *Ddx21* is enriched in ventricular cardiomyocytes during embryonic heart development

Given the association between reduced *DDX21* expression and impaired cardiomyocyte proliferation in CHD, we next examined the physiological expression pattern of *Ddx21* during heart development. Analysis of a publicly available single-cell transcriptomic dataset (GSE193346) spanning mouse cardiac development from E10.5 to P9 revealed broad *Ddx21* expression across cardiac cell populations, with particularly high expression in ventricular cardiomyocytes (**Figure S3A**). *Ddx21* expression was the highest during embryonic development and progressively declined toward late gestation, followed by a marked reduction after birth (**Figure S3B**). Comparison of atrial and ventricular cardiomyocytes further demonstrated consistently higher *Ddx21* expression in ventricular cardiomyocytes, reaching a peak at approximately E13.5 before declining toward the postnatal period (**Figure S3C**). These findings demonstrate that *Ddx21* is developmentally regulated and enriched in the ventricular myocardium during active ventricular growth.

### 2.4 Loss of *Ddx21* in *SM22α/Tagln* lineage causes perinatal lethality and defective cardiac morphogenesis

To determine the requirement for *DDX21* in cardiovascular development, we designed and generated a conditional *Ddx21* floxed mouse line (*Ddx21^fl/fl^*), in which exons 2-11 encoding the functional helicase domain were flanked by loxP sites (**Figure 3A**). *Ddx21^fl/fl^* mice were subsequently crossed with *SM22α-Cre* (*Tagln-Cre*) mice to conditionally delete *Ddx21* within the *SM22α* lineage, which includes transiently labeled embryonic myocardium and the smooth muscle compartment.^19,20^ Successful Cre-mediated recombination was confirmed by genotyping (**Figure S4A-B**), and depletion of DDX21 protein in embryonic hearts was verified by Western blotting (**Figure S5D**).

**Figure 3.**
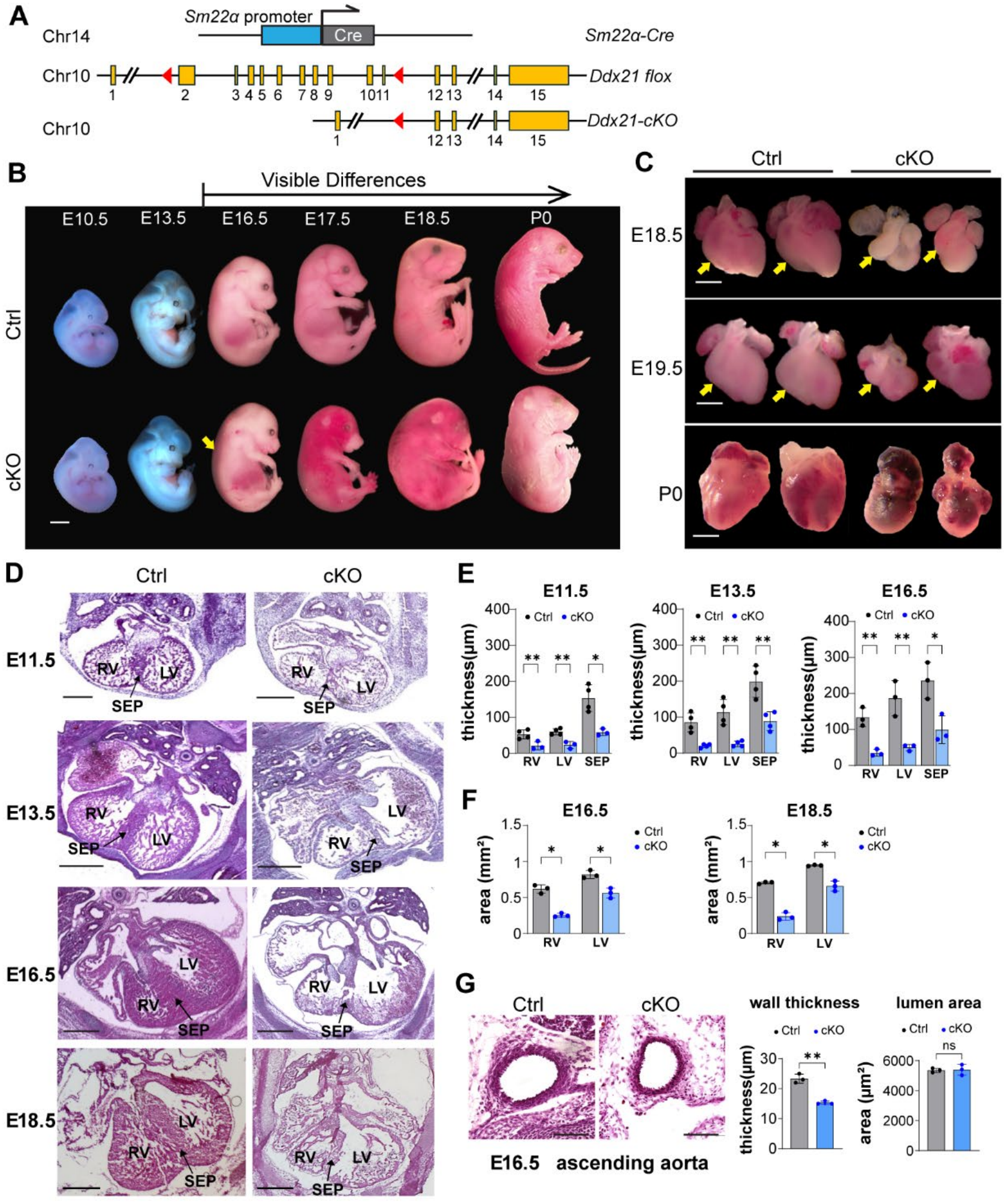
Conditional deletion of *Ddx21* in cardiovascular lineage results in defective ventricular development and perinatal lethality. (A) Conditional knockout strategy: embryonic CM&VSMC-specific deletion of Ddx21 was generated using *Sm22α-Cre*. (B) Gross morphology of control heterozygous (Ctrl, *SM22α^Cre/+^*;*Ddx21^fl/fl^* or *Ddx21*-cHet*^Sm22α^*) and littermate conditional knockout (cKO, *Sm22α^Cre/+^*;*Ddx21^fl/fl^* or *Ddx21*-cKO*^Sm22α^*) embryos at the indicated ages. Yellow arrow denotes mild abnormality in the cKO embryo at E16.5. Scale bar =2mm (C) Gross morphology of embryonic hearts from control and cKO groups at perinatal stages. Yellow arrows denote right ventricles that exhibit the most remarkable difference. Scale bar =1mm (D) Representative H&E-stained chest sections of control and cKO embryos. RV, right ventricle. LV, left ventricle. SEP, septum. Scale bar =500μm (E) The thickness of RV, LV and SEP across multiple developmental stages. (F) The chamber areas of RV or LV in the indicated developmental stages. (G) Representative H&E-stained cross-sections of ascending aortas from control and cKO embryos, and measurement of wall thickness and lumen areas. Scale bar =150μm. Two-tailed Student’s *t*-test was performed to compare two groups (*P* values: * < 0.05, ** < 0.01)

Initial breeding was performed using *SM22α-Cre* heterozygous (*SM22α-Cre^+/-^*) mice to determine the viability and phenotype of *Ddx21* conditional mutants. No homozygous conditional knockout (*SM22α-Cre*^+/-^;*Ddx21^fl/fl^*) mouse was recovered at weaning, indicating preweaning lethality. In contrast, *Ddx21* heterozygous conditional mutants (*SM22α-Cre*^+/-^;*Ddx21^fl/+^*) and *Ddx21^fl/fl^* littermates were viable and exhibited no apparent differences in growth, gross morphology, or survival until up to 3 months of age.

To define the developmental onset and progression of the homozygous knockout phenotype, we subsequently established timed matings between *SM22α-Cre*^+/+^;*Ddx21^fl/+^* and *Ddx21^fl/fl^* mice. This breeding strategy increased the efficiency of generating homozygous conditional knockout embryos and produced two expected genotypes at equal frequencies: *SM22α-Cre*^+/-^;*Ddx21^fl/fl^* (cKO) and *SM22α-Cre*^+/-^;*Ddx21^fl/+^* (heterozygous). Given the absence of detectable developmental or adult phenotypes in heterozygous animals during the initial breeding studies, heterozygous littermates were used as controls for subsequent embryonic analyses.

Gross morphology of cKO and the control heterozygous embryos were examined at E10.5, E13.5, E16.5, E17.5, E18.5, and P0 (**Figure 3B**). At E10.5 and E13.5, cKO embryos were grossly indistinguishable from control littermates. Overt abnormalities first became apparent at around E16.5, when cKO embryos began to exhibit mild edema and hemorrhage. These abnormalities became progressively more pronounced during late gestation, with increasingly evident hemorrhage and edema at E17.5 and E18.5.

Although cKO offspring were expected at a Mendelian frequency of 50% in these timed matings, their recovery declined substantially around birth. At P0, cKO animals accounted for, on average, approximately 25% of recovered offspring, accompanied by a reduction in average litter size to 5 pups per litter (**Figure S5B-C**). The cKO pups were sparsely obtained at birth and were distinguishable by their pallor phenotype. Some were found dead at birth, whereas those born alive did not survive beyond approximately 2 hours. These observations demonstrate that loss of *Ddx21* in the *SM22α* lineage results in predominantly late gestational or perinatal lethality.

Gross examination of isolated hearts at late gestational or perinatal stages revealed prominent abnormalities in cardiac development (**Figure 3C**). At E18.5 and E19.5, *Ddx21* cKO hearts exhibited visibly smaller and underdeveloped ventricles compared with littermate controls, with the right ventricle particularly affected. This phenotype persisted at P0. The preferential involvement of the right ventricle was notable given our single-cell analysis of HRHS-associated PA-IVS iPSC-derived cardiac cells, in which the greatest reduction in *DDX21* expression was in right ventricular-like cardiomyocytes (**Figure 2G**). These findings indicate that loss of *Ddx21* in the *SM22α* lineage profoundly disrupts ventricular morphogenesis, with the right ventricle showing particular vulnerability.

Histological examination revealed that cardiovascular structural abnormalities preceded the onset of gross developmental defects in Ddx21 cKO embryos. H&E staining of transverse heart sections showed a reduction of ventricular myocardial thickness as early as E11.5 (**Figure 3D, E**), when cKO embryos remained grossly indistinguishable from littermate controls. The ventricular wall defect became progressively more pronounced during subsequent development and was visibly apparent at E16.5 and beyond. At this late gestational stage, the reduction in ventricular chambers of cKO embryos were more pronounced. More importantly, a more dramatic reduction occurred in RV (**Figure 3F**), which echoes the human HRHS characterization.

Structural abnormalities were also detected in the developing vasculature. For example, at E16.5, the ascending aortic wall was visibly thinner in *Ddx21* cKO embryos than in littermate controls (**Figure 3G**). However, there was no significant difference in lumen sizes between control and cKO groups. Notably, deletion of *Ddx21* using the smooth muscle-restricted *Myh11-Cre* driver^21^ resulted in thinner vascular wall but did not cause any visibly phenotypical differences (**Figure S4D**). This suggests that *Ddx21* loss in the smooth muscle compartment alone is insufficient to account for the severe developmental defects observed in *SM22α*-Cre lineage deletion.

### 2.5 Loss of *Ddx21* impairs cardiovascular cell proliferation

Given the positive association between *DDX21* expression and cardiovascular cell proliferation, we next investigated whether *DDX21* deficiency impairs proliferative activity. We first assessed cell proliferation in developing hearts and aortas of *Ddx21* cKO embryos. Immunofluorescence staining for smooth muscle α-actin (SMA), which labels cardiomyocytes and vascular smooth muscle cells during embryonic development, was combined with Ki67 staining to identify proliferating cells. Compared with littermate controls, *Ddx21* cKO embryos exhibited significantly reduced Ki67-positive cells in both the ventricular myocardium (**Figure 4A**) and ascending aortic wall (**Figure 4B**), quantitively indicating impaired cardiovascular cell proliferation (**Figure 4C**).

**Figure 4.**
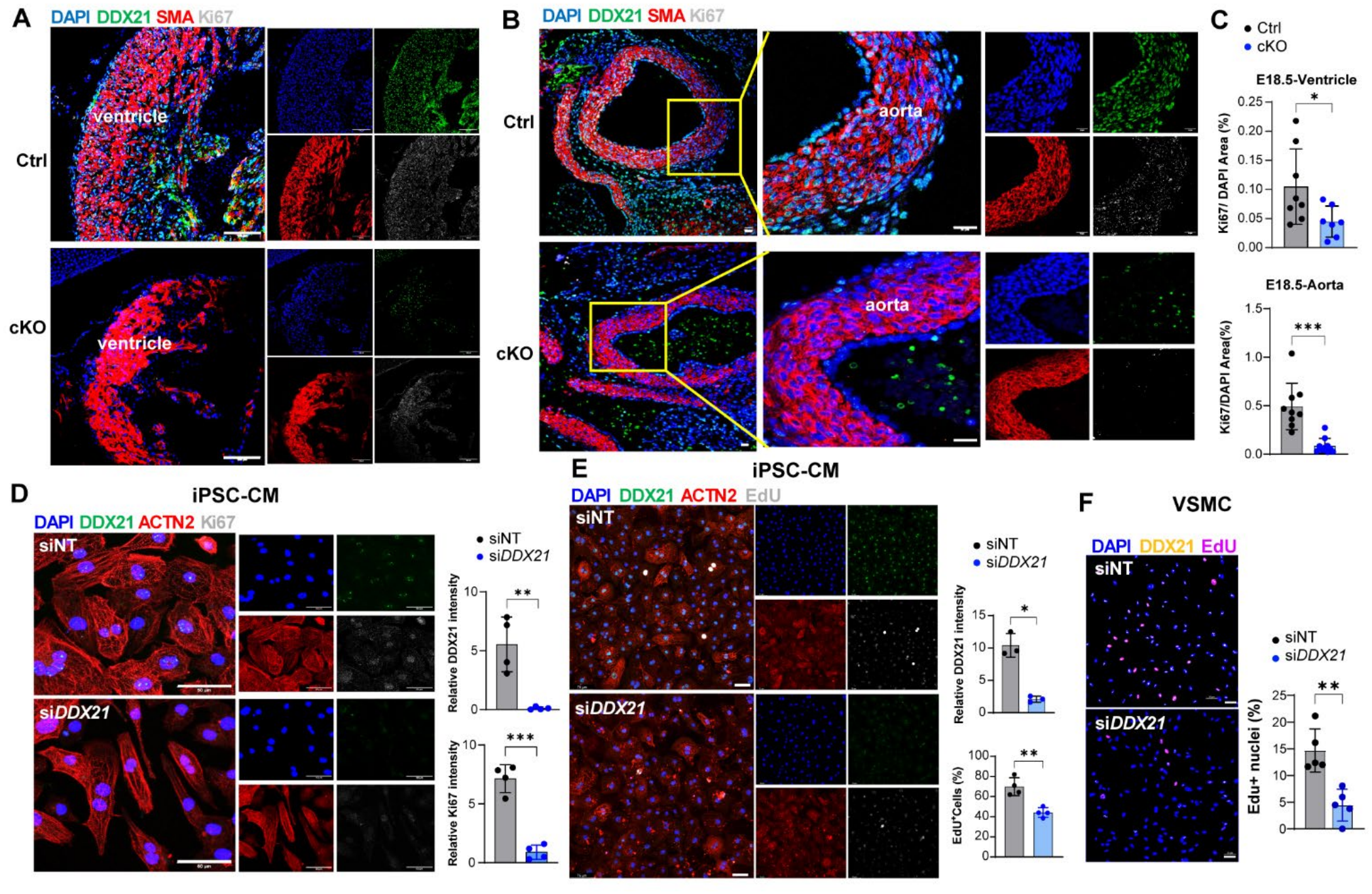
Loss of DDX21 Impairs Cardiomyocyte and Vascular Smooth Muscle Cell Proliferation. Representative confocal images of E18.5 heart (A) and aorta (B) sections immunostained for DDX21 (green), SMA (red), Ki67(grey), and DAPI (dark blue). Ctrl = *Ddx21*-cHet*^Sm22α^*. cKO = *Ddx21*-cKO*^Sm22α^*. Scale bar in A =100μm, in B =20μm. (C) Quantification of Ki67-positive CMs (Ctrl n=8, cKO n=7 hearts) and VSMCs (Ctrl n=9, cKO n=7 aortas). (D) Cultured human iPSC-CM cells treated by siRNA non-targeting (siNT) or against *DDX21*(si*DDX21*). After fixation cells were immunostained for DDX21 (green), ACTN2 (red), Ki67(grey), and DAPI (dark blue). Quantification of relative fluorescence intensity of DDX21 and Ki67 (n=4). Scale bar =50μm. (E-F) EdU staining along with indicated immunostaining on CM or VSMC cells after siRNA treatment (n=3 for CM and n=5 for VSMC). Scale bar =50μm. Two-tailed Student’s *t*-test was performed to compare two groups (*P* values: * < 0.05, ** < 0.01, *** <0.001)

To further determine whether DDX21 directly contributes to the proliferation activity of CMs and VSMCs, we performed siRNA-mediated *DDX21* knockdown in cultured human iPSC-CMs and primary VSMCs. Cell proliferation was assessed by Ki67 immunostaining or EdU incorporation. Consistent with the in vivo findings, DDX21 depletion significantly reduced proliferative activity in both cell types (**Figure 4D-F**). Together, these findings demonstrate that DDX21 is required to maintain proliferation of CMs and VSMCs.

### 2.6 Loss of *DDX21* suppresses Cell Cyle transcriptional programs in CMs and VSMCs

To investigate the transcriptional changes associated with *DDX21* deficiency, we performed bulk RNA sequencing in human iPSC-CMs and primary VSMCs following transfection with *DDX21*-targeting siRNA (si*DDX21*) or non-targeting control siRNA (siNT) (**Figure 5A&F**). Gene set enrichment analysis (GSEA) revealed that the G2/M checkpoint and E2F targets were among the most significantly downregulated pathways in both cell types. This downregulation is visually represented in GSEA plot by a downward-trending enrichment curve peaking on the right side of the ranked list (**Figure 5E**). Notably, the E2F target pathway strongly correlates with the G1/S transition and S phase of the cell cycle. Besides, nearly all of the top 20 down-regulated pathways were associated with cell cycle progression, mainly mitotic regulations (**Figure 5C&H**). This suggests that loss of *DDX21* resulted in an overall change in cell cycle progression, rather than a block at one specific checkpoint.

**Figure 5.**
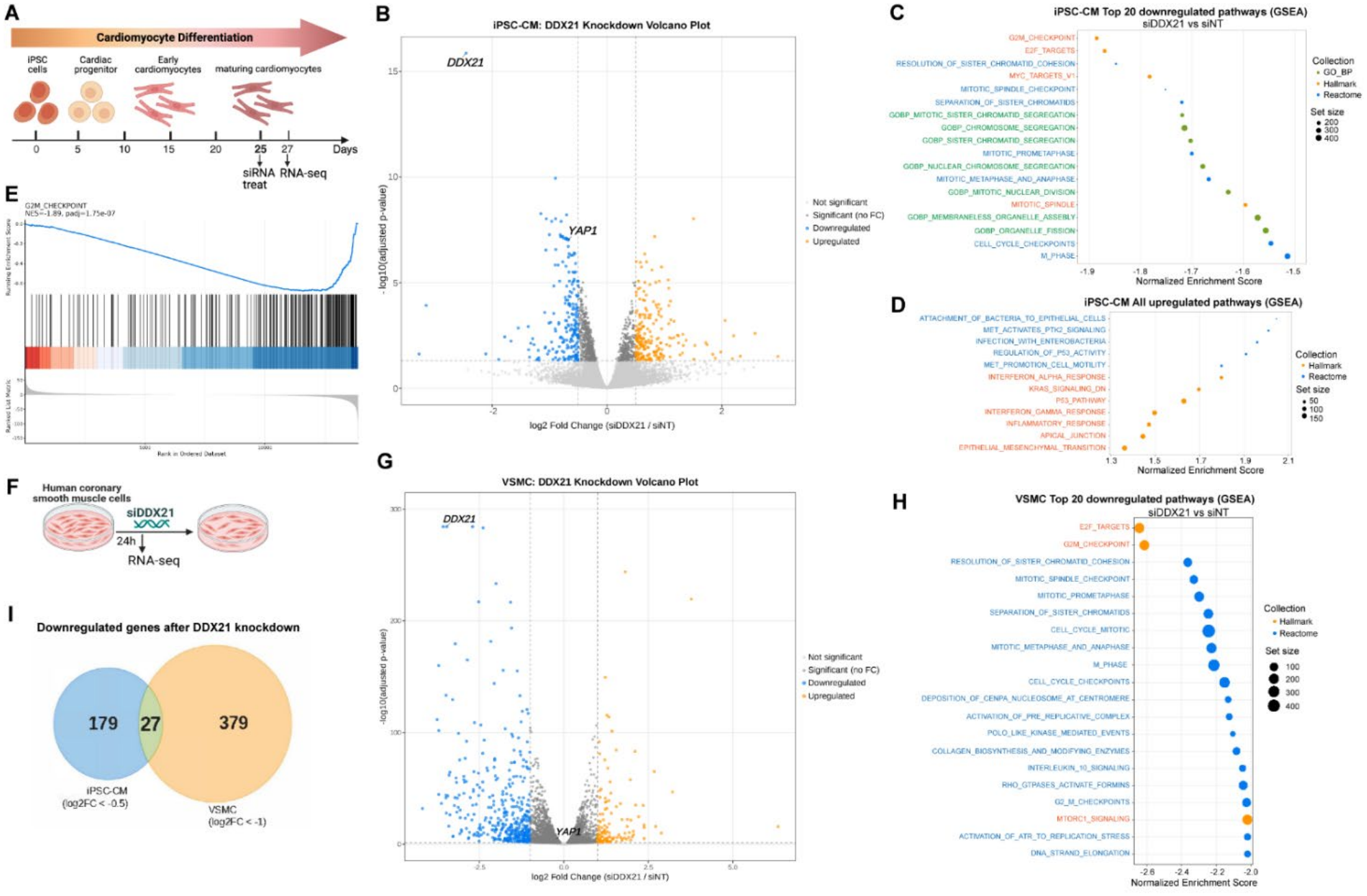
*DDX21* Deficiency Suppresses Shared Cell Cycle Transcriptional Programs and Reveals Cardiomyocyte-Selective *YAP1* Downregulation. (A) In vitro differentiation of cardiomyocyte derived from human iPSC. (B) Volcano Plot of bulk RNA-sequencing from iPSC-CMs treated with siRNA against *DDX21* compared to control siRNA (siNT). *n*=3 (C) Top 20 Gene Set Enrichment Analysis (GSEA) pathways in the downregulated genes in iPSC-CM. (D) All GSEA enriched pathways in the upregulated genes in iPSC-CM. (E) GSEA enrichment plot for the G2M_CHECKPOINT pathway in iPSC-CM. The profile illustrates a significant enrichment in si*DDX21* (downregulated). The blue line tracks the running enrichment scores (ES), vertical black bars indicate individual gene hits, and the bottom profile displays the gene ranking metric. (F) Human coronary artery smooth muscle cells culture and siRNA treatment. (G) Volcano Plot of bulk RNA-sequencing from VSMCs treated with siRNA against *DDX21* compared to control siRNA (siNT). *n*=3 (H) To 20 Gene Set Enrichment Analysis (GSEA) pathways in the downregulated genes in VSMCs. (I) Overlap of the downregulated genes in iPSC-CM and VSMCs.

We next compared the downregulated genes between iPSC-CMs and VSMCs to identify shared DDX21-dependent transcriptional program. Applying adjusted *P* values < 0.05 and log2 fold-change thresholds of < -0.5 for iPSC-CMs and < -1 for VSMCs, we identified 206 and 406 significantly downregulated genes, respectively. Among these, 27 genes were shared between the two cell types (**Figure 5I**). Using a common background of 14,126 genes tested in both datasets, Fisher’s exact test demonstrated significant enrichment of overlapping downregulated genes (odds ratio 10.42, *P* = 2.8x10^-17^), indicating the overlap is 10-fold enriched over random expectation. These shared genes were predominantly involved in cell cycle and mitotic regulation, including *CDK1, PBK, RRM2, ASPM, NEK2, ANLN, SPC25*, and so on. Notably, *DDX21* itself was among the overlapping genes, with log2 fold changes of -2.45 in iPSC-CMs and -3.47 in VSMCs, confirming effective knockdown in both experiments.

Despite these shared transcriptional changes, cell type specific changes were also evident. Of particular interest, *YAP1*, a well-established regulator of CM proliferation and cardiac development, was among the 10 most downregulated genes in *DDX21*-depleted iPSC-CMs. In contrast, *YAP1* expression was only modestly altered in VSMCs, without reaching statistical significance (**Figure 5B&G**). These findings suggest that, although *DDX21* regulates a common cell cycle transcriptional program in both cardiovascular cell types, its downstream regulatory networks may differ, with *YAP1* representing a potentially important cardiomyocyte-specific effector.

Analysis of upregulated genes further revealed distinct responses between the two cell types. There were no prominently enriched pathways identified among upregulated genes in VSMCs. In contrast, *DDX21*-depleted iPSC-CMs exhibited enrichment of pathways associated with type I interferon responses and p53 signaling. Given the established functions of *DDX21* in RNA metabolism,^15,22,23^ these findings raise the possibility that *DDX21* deficiency perturbs RNA homeostasis and activates cellular stress and innate immune signaling. Together, these transcriptomic analyses identify cell cycle suppression as a prominent shared consequence of *DDX21* depletion while revealing additional CM-specific transcriptional responses, including *YAP1* downregulation and activation of stress-associated pathways.

### 2.7 DDX21 Deficiency Suppresses YAP1 Expression in Cardiomyocytes

Given the pronounced downregulation of *YAP1* identified by transcriptomic analysis, we next investigated whether DDX21 deficiency affects YAP1 protein expression. Western blot analysis demonstrated a marked reduction in YAP1 protein abundance following siRNA-mediated DDX21 knockdown (**Figure 6A**). Consistently, immunofluorescence staining for YAP1 together with a cardiomyocyte marker confirmed reduced YAP1 expression in DDX21-depleted iPSC-CMs compared with non-targeting controls (**Figure 6B**).

**Figure 6.**
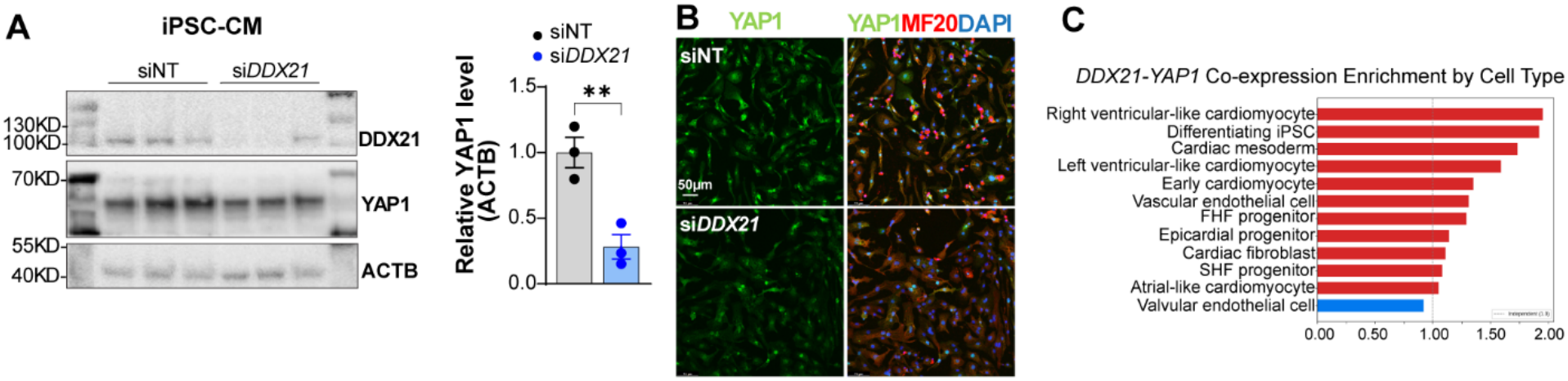
DDX21 deficiency suppresses YAP1 expression in Cardiomyocytes, with Coordinated Expression During Human Cardiac Differentiation. (A) Western blots and quantification of DDX21 and YAP1 expression from protein lysates of iPSC-CMs treated by indicated siRNAs. (B) Immunofluorescence staining of YAP1 along with cardiomyocyte marker MF20 on iPSC-CMs treated by siRNAs. (C) Co-expression fold-enrichment analysis of *DDX21* and *YAP1* across 12 annotated cell types in GSE223414. Data are presented as mean±SEM. Statistical significance was determined using students t-test. (*P* values: ** < 0.01)

To further explore the potential relevance of the DDX21-YAP1 relationship to human cardiac development, we reanalyzed the PA-IVS single cell RNA-seq dataset shown in **Figure 2**. Visualization of *YAP1* expression on UMAP projections revealed a distribution pattern resembling that of *DDX21* (**Figure S2D**), with coordinated changes across differentiation stages and between PA-IVS and control cells (**Figure S6**). We further examined the co-expression of *DDX21* and *YAP1* across iPSC-derived cardiac cell populations. Fold enrichment was calculated as the observed fraction of *DDX21/YAP1* double-positive cells divided by the expected fraction under independent detection, defined as the product of the individual gene-detection frequencies. Co-expression enrichment analysis revealed that right ventricular-like cardiomyocytes exhibited the strongest enrichment among the annotated cell types (**Figure 6C**). These findings suggest a coordinated expression pattern of *DDX21* and *YAP1* during cardiomyocyte differentiation, particularly in right ventricular-like cardiomyocytes, which is directly relevant to the right ventricular hypoplasia associated CHD.

These findings identify *YAP1* as a candidate downstream effector of *DDX21* in cardiomyocytes and reveal a coordinated *DDX21*-*YAP1* expression pattern in human iPSC-derived cardiac cells, supporting a potential contribution of this regulatory axis to cardiomyocyte proliferation and ventricular development.

### 2.8 DDX21 Deficiency Promotes EZH2-Dependent Histone H3 lysine 27 Trimethylation

Given the widespread downregulation of cell cycle genes following DDX21 depletion, we next explored whether epigenetic alterations might contribute to these changes. We focused on histone H3 lysine 27 trimethylation (H3K27me3), a repressive chromatin modification associated with transcriptional silencing. Immunostaining of embryonic hearts revealed increased H3K27me3 levels in *Ddx21* conditional knockout embryonic hearts compared with littermate controls (**Figure 7A**). Consistently, siRNA-mediated DDX21 depletion significantly increased H3K27me3 levels in cultured human iPSC-CMs and human primary VSMCs (**Figure 7B-C**).

**Figure 7.**
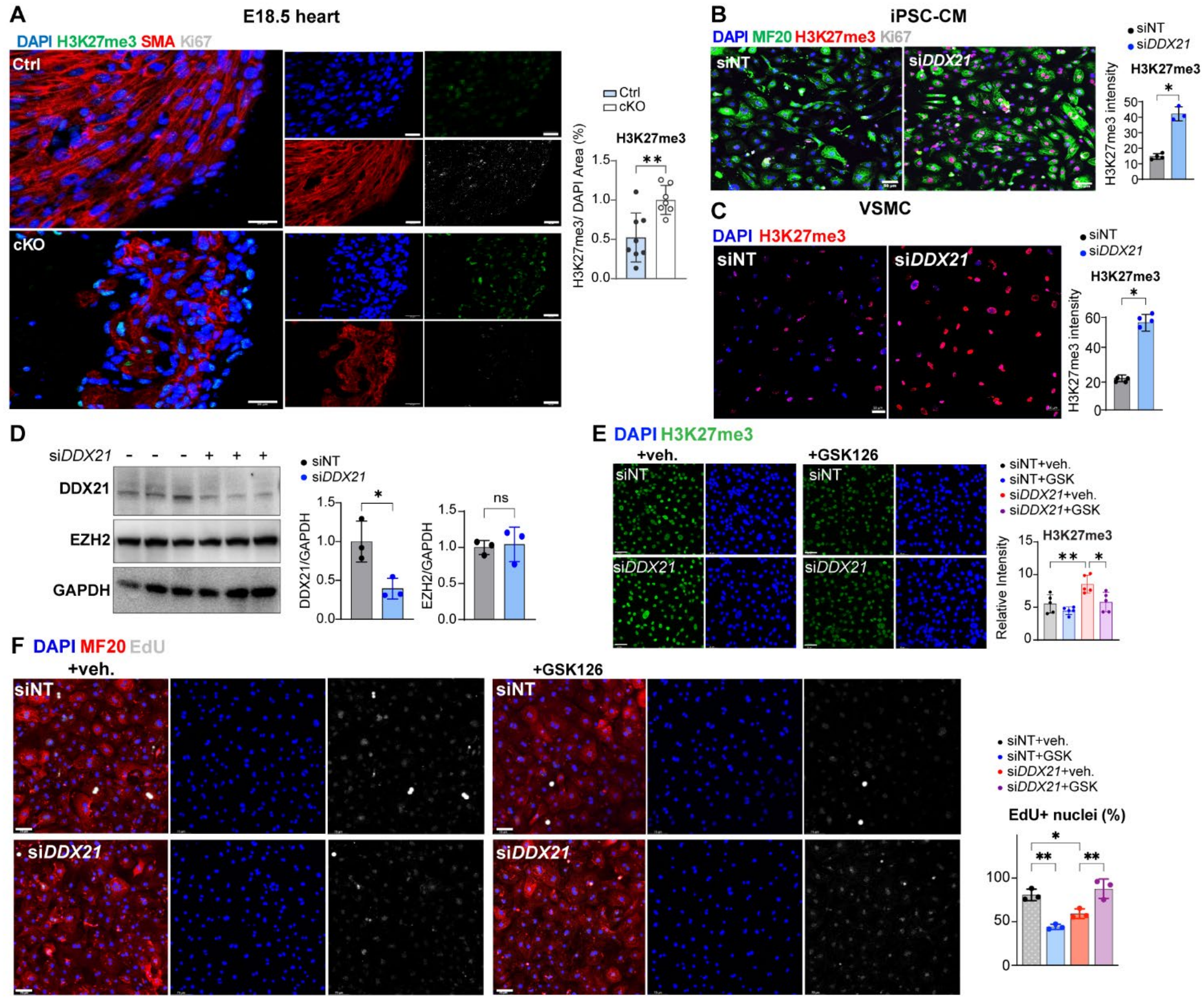
DDX21 deficiency promotes EZH2-dependent H3K27 trimethylation. (A) Representative immunofluorescence images and quantification of H3K27me3 staining in embryonic hearts from control and Ddx21 conditional knockout (cKO) mice. *n*=8, scale bar =20μm. (B-C) Representative immunofluorescence images and quantification of H3K27me3 levels in human iPSC-CMs and VSMCs following transfection with non-targeting control siRNA (siNT) or DDX21-targeting siRNA (si*DDX21*).*n*=3(B) or 4(C), scale bar =50μm. (D) Representative Western blots and densitometric quantification of EZH2 protein abundance following DDX21 knockdown, showing no significant change in EZH2 expression. (E) Representative immunofluorescence images and quantification of H3K27me3 levels following treatment with siNT or siDDX21 in the presence or absence of the EZH2 inhibitor GSK126. GSK126 attenuated the increase in H3K27me3 induced by DDX21 depletion. *n*= 5, scale bar =50μm. (F) EdU incorporation in CMs treated with siDDX21 and GSK126. *n*= 3, scale bar =50μm. Data are presented as mean±SEM. Statistical significance was determined using students t-test. (*P* values: * < 0.05, ** < 0.01)

To determine whether increased H3K27me3 was associated with changes in the abundance of its major catalytic regulator, EZH2, we examined EZH2 protein expression following DDX21 depletion. Despite the increase in H3K27me3, EZH2 protein levels remained unchanged (**Figure 7D**).

We further examined the effect of pharmacological EZH2 inhibition using GSK126, a selective inhibitor of EZH2 methyltransferase activity. Cells were treated with 1μM GSK126 for 24 hours before analysis. Immunofluorescence analysis demonstrated that GSK126 treatment attenuated the increase of H3K27me3 induced by DDX21 knockdown (**Figure 7E**). Together, these findings suggest that DDX21 contributes to the regulation of H3K27me3 in cardiovascular cells and that the increased H3K27me3 following DDX21 deficiency is sensitive to pharmacological EZH2 inhibition.

To determine whether increased H3K27me3 contributed to impaired CM proliferation following DDX21 depletion, we assessed EdU incorporation in iPSC-CMs treated with GSK126. Interestingly, GSK126 exerted opposite effects on CM proliferation depending on DDX21 status. In control iPSC-CMs, GSK126 treatment reduced the proportion of EdU-positive cells. In contrast, GSK126 restored EdU incorporation in DDX21-depleted iPSC-CMs (**Figure 7F**). These differential responses prompted us to investigate whether GSK126 could potentially interact with DDX21. Molecular docking analysis predicted a potential binding interaction between GSK126 and DDX21 (**Figure S7**). These findings suggested that excessive H3K27me3 accumulation contributed to impaired CM proliferation following DDX21 depletion. They also raised the possibility of an additional pharmacological effect of GSK126 on DDX21.

## 3. Discussion

Cardiomyocyte proliferation is the major driver of cardiac morphogenesis during development. Recent transcriptomic studies from independent groups demonstrated a close association between cardiomyocyte proliferation and CHDs. However, the molecular regulators underlying these processes and their contributions to CHDs remain incompletely understood. In the present study, we identify DDX21 as an important regulator of cardiomyocyte proliferation associated with development and diseases. Our transcriptomic analyses revealed broad suppression of cell cycle associated genes following DDX21 depletion, with YAP1 emerging as a potentially important downstream regulator in cardiomyocytes.

Notably, several features of the cardiac phenotype observed following *Ddx21* deletion resemble those reported in *SM22α-Cre*-mediated *Yap1*-deficient mice, including impaired myocardial growth, reduced aortic wall thickness, and late-gestational/perinatal lethality.^24^ However, the two models are not phenotypically identical. In particular, shortening of the brachiocephalic artery was reported following *Yap1* deletion but was not observed in our Ddx21 cKO mice. This phenotypic distinction is consistent with our transcriptomic findings, in which DDX21 depletion significantly reduced YAP1 expression in cardiomyocytes but not in VSMCs. Together, these observations suggest that the DDX21-YAP1 relationship may be cell type dependent and particularly relevant to cardiomyocyte proliferation during development.

The limitation, however, is the use of adult human VSMCs rather than developmentally comparable iPSC-derived VSMCs. Although cultured VSMCs undergo phenotypic modulation and share several characteristics with developing VSMCs, including active proliferation, increased synthetic activity, and reactivation of developmental gene programs. Differences in their developmental and epigenetic states may persist. Future studies using iPSC-derived VSMCs are needed to determine whether the differential regulation of YAP1 by DDX21 reflects cell type specificity or differences in developmental stage.

The potential developmental relevance of this relationship is further supported by our analysis of a PA-IVS iPSC-derived single-cell dataset. The HRHS-associated PA-IVS is a congenital heart defect characterized by pulmonary valve atresia and varying degrees of right ventricular hypoplasia, resembling the pronounced right ventricular underdevelopment observed in our *Ddx21* cKO mice. However, the dataset contains only one biological sample per differentiation time point within each condition, limiting the assessment of biological variability. Further validation of the use of independently derived patient and control iPSC lines is needed.

Although these findings implicate YAP1 as a potential downstream effector of DDX21 in cardiomyocytes, the molecular mechanisms by which DDX21 regulate transcriptional programs remain unclear. Beyond its established functions in RNA metabolism, emerging evidence suggests that DDX21 participates in the regulation of gene transcription.^11,25–27^ Previous studies support the role for DDX21 in chromatin-associated transcriptional regulation. DDX21 preferentially occupies transcriptionally active promoters that are depleted of repressive histone marks, including H3K27me3.^11^ Moreover, DDX21 interacts with the H3K27me3 demethylase JMJD3/KDM6B and facilitates transcription through the resolution of R-loops.^28^ Consistent with these reports, our study demonstrates increased H3K27me3 following DDX21 deficiency. However, whether DDX21 influences PRC2 activity, chromatin recruitment, or H3K27me3 turnover remains to be determined.

Our findings suggest that epigenetic regulation contributes to DDX21-dependent CM proliferation. DDX21 deficiency increases global H3K27me3 levels without altering EZH2 protein abundance. Pharmacological inhibition of EZH2 with GSK126 attenuated H3K27me3 accumulation and restored proliferation in DDX21-depleted CMs. These findings support a functional contribution of excessive H3K27me3 accumulation to impaired CM proliferation. In cancer cells, EZH2 promotes proliferation by repressing genes that restrict cell cycle progression. Accordingly, pharmacological inhibition of EZH2 often suppresses cancer cell proliferation. In contrast, our findings suggest that excessive H3K27me3 accumulation restricts proliferation in DDX21-deficient CMs. This distinction highlights the context-dependent role of EZH2-mediated transcriptional repression in cell proliferation.

An unexpected finding is that GSK126 exerts opposite effects on CM proliferation depending on DDX21 status. GSK126 restores proliferation in DDX21-depleted CMs but suppresses proliferation in control CMs. To explain this, we investigated the possibility of direct interaction between GSK126 and DDX21. Indeed, molecular docking analysis predicted a potential binding interaction. Given the pro-proliferative function of DDX21, interference with DDX21 activity may explain the antiproliferative effect of GSK126 in control CMs. However, direct binding and functional inhibition of DDX21 by GSK126 require experimental validation.

DDX21 has also been implicated in p53-associated cellular stress responses. Calo et al. demonstrated that DDX21 dysfunction induces nucleolar stress and p53-associated apoptosis in cranial neural crest cells.^11^ Santoriello et al. further implicate DDX21 in nucleotide stress responses in neural crest and melanoma cells.^15^ More directly relevant to cardiovascular development, Koltowska et al. identify Ddx21 as an essential regulator of endothelial proliferation during lymphangiogenesis.^12^ Ddx21 deficiency impairs ribosome biogenesis and increases p53 and p21 expression, leading to cell cycle arrest. Importantly, p53 inhibition partially rescues the lymphatic defects. These findings establish a functional link between DDX21 and p53 signaling. Consistent with these reports, our transcriptomic analysis reveals enrichment of p53-associated pathways following DDX21 depletion in iPSC-CMs. This suggests that p53 signaling may contribute to the impaired cardiomyocyte proliferation observed in our study. However, direct assessment of p53 activation and its functional contribution have not been explored in this study.

In summary, our study identifies DDX21 as an important regulator of cardiovascular development and cell proliferation. DDX21 deficiency impairs ventricular development, causes perinatal lethality, and suppresses cell cycle program in CMs and VSMCs. Our findings also reveal cardiomyocyte-selective YAP1 downregulation and increased H3K27me3 following DDX21 depletion. Pharmacological inhibition of EZH2 attenuates H3K27me3 accumulation and restores proliferation in DDX21-mediated cell proliferation. Together with the reported links between DDX21 and p53 signaling, these observations suggest that DDX21 supports cardiovascular development through multiple regulatory mechanisms. Further studies are needed to define their individual contributions and potential interactions.

## 4. Methods

### 4.1 Public RNA-sequencing datasets analysis

Bulk or single cell RNA-sequencing datasets, either publicly available (GSE233349, GSE188238, GSE130699, and GSE223414) or generated in house, were analyzed by AI Agent, Biomni (biomni.standford.edu) and then independently validated by human bioinformaticians (BioAnalytics Solutions Inc.). Briefly, GSE number was provided, or raw data was uploaded to Biomni and it was requested to perform analysis and generate figures including UMAP, cell clusters split by condition and/or time point, subclusters, gene expression on UMAP, cell cycle analysis, Fold Change heatmaps and so on.

Single cell RNA-sequencing of mouse embryonic and neonatal hearts (GSE193346) was analyzed in UCSC Cell Browser^29^ and the figures of expression levels of *Ddx21* across cell types and developmental stages were generated using the built-in tool.

### 4.2 Generation of Ddx21 conditional knockout mice and timed breeding

Animal procedures were approved by the Institutional Animal Care and Use Committee of Augusta University and Temple University. A conditional *Ddx21* allele was designed with loxP sites flanking exons 2-11 of the *Ddx21* gene, which encode the functional helicase domain. The Ddx21 floxed mouse line (*Ddx21^fl/fl^*) was designed by us and generated by BIOCYTOGEN (Boston). *Ddx21^fl/fl^* mice were crossed with *SM22a-Cre* (or *Tagln-Cre*) mice (provided by Dr. Joseph Miano) or *Myh11-Cre* heterozygous mice (provided by Dr. Jiliang Zhou) to achieve conditional deletion of Ddx21 in the *SM22a* or *Myh11* lineage. Offspring were genotyped for the Ddx21 floxed allele and Cre transgene using genomic DNA isolated from ear tissue. Cre-mediated recombination of the *Ddx21* floxed allele in the aorta of adult *Myh11-Cre*;*Ddx21^fl/fl^* was confirmed by PCR. Depletion of DDX21 protein in embryonic heart tissue (at E18.5) was further verified by Western blotting.

For initial breeding and assessment of postnatal survival, *SM22a*-Cre heterozygous mice or were used to generate Ddx21 conditional knockout and littermate control animals. For timed embryonic studies, the breeding strategy was subsequently optimized to increase the yield of homozygous Ddx21 conditional knockout embryos. *SM22a-Cre*^+/+^;*Ddx21^fl/+^* mice were crossed with *Ddx21^fl/fl^* mice, generating two expected offspring genotypes at a 1:1 Mendelian ratio: *SM22a-Cre*^+/-^;*Ddx21^fl/fl^* (cKO) and *SM22a*-Cre^+/-^;*Ddx21^fl/+^* (heterozygous littermate controls). This strategy ensured that both experimental and control offsprings carried a single copy of the *SM22a-Cre* transgene. Heterozygous littermates were used as controls for embryonic studies based on the absence of detectable developmental or adult phenotypes in *Ddx21* heterozygous conditional mutants established during the initial reeding studies.

For timed pregnancies, females were examined for vaginal plugs each morning, and noon on the day a plug was detected was designated embryonic day 0.5 (E0.5). Pregnant females were euthanized at the indicated embryonic stages, and embryos were collected, photographed, and genotyped. Embryos were subsequently collected for morphological, histological, and molecular analyses as described below. Newborn offspring were designated postnatal day 0 (P0) on the day of birth.

### 4.3 Mouse embryo harvest

Embryos were harvested at specified embryonic ages. Embryonic head and lower dorsal parts were removed by surgical knife and only the dissected chest part was subjected to fixation with cold 4% Paraformaldehyde overnight at 4°C. The fixed tissues were dehydrated with 70% ethanol overnight at 4°C and then subjected to either OCT embedding (for cryosections) or paraffin embedding (for paraffin sections).

### 4.4 Histological and immunofluorescence staining

For histological analysis, paraffin sections are preferred for H&E staining and morphometric analysis, whereas cryosections are preferred from immunofluorescence staining and fluorescence intensity quantification.

Paraffin-embedded sections (5μm) were deparaffinized, rehydrated, and subjected to standard hematoxylin and eosin (H&E) staining.

OCT-embedded frozen sections (5-8μm) were removed from the -80°C freezer and air-dried at room temperature for 10-20 minutes. The tissue sections were outlined with a hydrophobic barrier pen to keep reagents contained. Sections were rehydrated by incubating in 1xPBS for 5-10 minutes and fixed in ice-cold acetone or 4% paraformaldehyde (PFA) for 5-10 minutes. Next, sections were rinsed 3 times in TBS-T (0.05% Tween-20) for 5 minutes each and permeabilized by incubating with 0.1%-0.25% Triton X-100 in PBS for 10 minutes, followed by PBS wash. The permeabilized sections were blocked in a blocking buffer (Cell Signaling Technology, 12411) for 30 to 60 minutes at room temperature. Primary antibodies (DDX21, Proteintech #10529-1-AP; DDX21, Invitrogen #PA5-99996; SMA/Alpha-Smooth Muscle Actin, Thermo Fisher Scientific MA1-06110; ACTN2, Proteintech #14221-1-AP; Ki67, BioLegend B463706; YAP1/YAP, Cell Signaling Technology #14074; MF20, DSHB MF 20; AB_2147781; H3K27me3, Active Motif 39155) were diluted in an Antibody Dilution solution (Cell Signaling Technology, 12378) by 1:100 or 1:200. The diluted primary antibodies were incubated with sections overnight at 4°C. After 3 times rinse in TBS-T, sections were incubated with secondary antibody (Alexa Fluor) with matched species for 1 hour at room temperature while strictly protected from light. After additional wash, Nuclear Stain with DAPI or Hoechst (1:1,000) was applied on sections for 5 minutes, followed by PBS rinse 3 times. Sections were mounted with Anti-Fade Fluorescence Mounting Medium (Abcam, AB104135) and kept at 4°C in the dark until imaging within 72 hours.

Fluorescence images were captured using a Leica TCS SP8 confocal laser scanning microscope (Leica Microsystems, Wetzlar, Germany).

### 4.5 Culture of primary cells and human vein or artery segments

Human induced pluripotent stem cells (iPSCs) were differentiated into cardiomyocytes using a monolayer/2D culture protocol. Cells were expanded in mTeSR^TM^1 media until they reached 80-90% confluency. Differentiation was carried out through the following sequential stages: 1) culture cells for two days in CDM3-C medium, comprising RPMI 1640 supplemented with 500ug/mL *Oryza sativa*-derived human albumin (A0237, Sigma-Aldrich), and 213 mg/mL L-ascorbic acid 2-phosphate supplemented with 10 μM CHIR-99021 (Selleckchem, S2924); 2) The medium was replaced with CDM3-C medium supplemented with 2μM WNT-C59 for an additional two days; 3) Cells were maintained in BASAL media (RPMI-1640 with B27 supplement, Thermo Fisher Scientific, 17504044) over a six-day period; 4) To purify the cardiomyocytes, cells were cultured for six days in glucose-free SELECTIVE media (RPMI-1640, no glucose, Gibco 11879-020) supplemented with B27; 5) Purified cardiomyocytes were dissociated using TryPLE Express Enzyme (Gibco 12604021) and replated into 6-well plates at a density of 1x10^5^ cells per well.

Human neonatal cardiomyocytes were purchased from Celprogen Inc. The coated plates and dishes and culturing media specific for these cells were purchased from the same company for 2D culture. Cardiomyocyte identity was confirmed by staining of cardiomyocyte markers such as MF20. The culture medium was refreshed every other day.

Human primary vascular smooth muscle cells were purchased from PromoCell^®^. Cells are maintained in VascuLife^®^ Basal Medium (Lifeline Cell Technology, LM-0002) supplemented with VascuLife^®^ SMC kit (Lifeline Cell Technology, LS-1040). The culture medium was refreshed every 3 days.

Human saphenous vein or internal mammary artery discarded segments were freshly obtained from patients undergoing coronary artery bypass grafting (CABG) procedure. The collection of samples and following experiments were exempted from human subject restrictions by the Institutional Review Board (IRB) at Augusta University. Segments were rinsed with sterile PBS and transversely sectioned into 5mm pieces. The control, uncultured pieces were subjected to immediate protein extraction. The remaining pieces were subjected to ex vivo culture. Segments were placed in 6-well plates for 7 days culturing in RPMI 1640 medium supplemented with 2 g/L NaHCO3, 100 IU/ml penicillin, 100 µg/ml streptomycin, 4 ml/L L-glutamine, and 30% fetal bovine serum (FBS), and incubated in regular tissue culture incubator at 37°C with a 5% CO2 atmosphere. The culture medium was refreshed every other day. At the time for harvesting, the segment pieces were rinsed with sterile PBS, liquid removed, snap-froze in liquid nitrogen and subjected to protein extraction.

### 4.6 siRNA knockdown and RNAseq analysis

Knockdown of DDX21 in cultured cells using ON-TARGETplus SMARTpool siRNA targeting *DDX21* or non-targeting siRNA control were purchased from Dharmacon^TM^. Lipofectamine 3000 (Invitrogen) was used as the transfection reagent per the manufacturer’s instruction. RNA or protein was isolated 24 or 48 hours post transfection.

Total RNA was extracted, using RNeasy Kit (QIAGEN), from cultured iPSC-CMs and VSMCs treated by siRNA against *DDX21* (si*DDX21*) or non-targeting (siNT). Samples were processed for RNAseq analysis by GENEWIZ with AZENTA NGS. Differential expression analysis and figures generation were performed using the AI Agent Biomni, followed by independent validation by human bioinformaticians (BioAnalytics Solutions Inc.).

### 4.7 EdU proliferation assay

Cell proliferation was assessed using the Click-iT EdU Alexa Fluor Imaging Kit (Thermo Fisher Scientific) following the manufacturer’s instructions. Cells were treated with EdU (for cardiomyocytes, 10μm and for VSMCs, 30 μm) for 4 hours until fixation with 10% PFA. Cells were stained as the protocol instructed and were visualized under fluorescence microscopy. The images were taken under confocal microscopy, and the intensity was quantified using Image J.

### 4.8 Western blotting

Total Protein was extracted from cultured cells or animal tissues using ice-cold lysis buffer (9803, Cell Signaling Technology) supplemented with a protease inhibitor cocktail (Sigma). Protein lysate was mixed with Laemmli Sample Buffer (Bio-Rad #1610747) and boiled for 5-10 minutes. Protein samples were separated on a 4%-15% Criterion TGX gel (Bio-Rad) using Tris-Glycine-SDS buffer. Proteins were transferred onto PVDF membranes using the Trans-Blot Turbo Transfer System (Bio-Rad #1704150) with the Trans-Blot Turbo Transfer Pack (Bio-Rad #1704275). Membranes were blocked with blocking buffer and then incubated overnight at 4°C with primary antibodies against DDX21 (Proteintech #10529-1-AP), ACTB (Sigma A5441), YAP1 (Cell Signaling Technology #14074), EZH2 (Invitrogen, MA5-18108) and GAPDH (Millipore #MAB374). After incubation, membranes were washed 3 times with PBST and incubated with secondary antibodies at 1:5000 dilution. Secondary antibodies include Goat anti-Rabbit (Novus Biologicals #NB7183) and Goat anti-Mouse (Novus Biologicals #NBP175130). After additional washes, membranes were developed using SuperSignal^TM^ Western Blot Substrate Bundle (Thermo Fisher Scientific). Protein bands intensity was quantified in Image J.

### 4.9 Statistical analysis

In vivo measurements and analysis were from at least 3 individual embryos per group. The control embryos were matched with littermate conditional knockout animals. All in vitro experiments were repeated at least 3 times independently. Statistical analysis was conducted with Graphpad Prism 10.0. Results are presented as mean±SEM. A two-tailed student’s t-test was performed for comparison between two groups, and a one-way ANOVA was performed for comparison among more than two groups. *P*<0.05 was considered statistically significant.

## Acknowledgements

This work was supported by grants from American Heart Association (TPA1141836, SCEFIA1156682 and CDA34110319 to W.Z., EIA AHA00219 to X.L., and Postdoctoral Fellowship 915887 to N.I.), Temple University seed fund to W.Z. and P.G., Augusta University Intramural Grants Program (IGPP00051 to W.Z.), and National Institutes of Health (R01HL122686 and R01HL139794 to X.L.).

## Reference

1 Yu, Y. et al. Abnormal Progenitor Cell Differentiation and Cardiomyocyte Proliferation in Hypoplastic Right Heart Syndrome. Circulation 149, 888–891 (2024). 10.1161/circulationaha.123.064213

2 Yu, Y. et al. Common and divergent cellular aetiologies underlying hypoplastic left heart syndrome and hypoplastic right heart syndrome. Eur Heart J 46, 1946–1949 (2025). 10.1093/eurheartj/ehaf121

3 Meier, A. B. et al. Cell cycle defects underlie childhood-onset cardiomyopathy associated with Noonan syndrome. iScience 25, 103596 (2022). 10.1016/j.isci.2021.103596

4 Miano, J. M., Fisher, E. A. & Majesky, M. W. Fate and State of Vascular Smooth Muscle Cells in Atherosclerosis. Circulation 143, 2110–2116 (2021). doi:10.1161/CIRCULATIONAHA.120.049922

5 Zhang, W. et al. Functional characterization of human IL-8 in vascular stenosis using a novel humanized transgenic mouse model. Vascul Pharmacol 157, 107438 (2024). 10.1016/j.vph.2024.107438

6 Zhang, W. et al. INKILN is a Novel Long Noncoding RNA Promoting Vascular Smooth Muscle Inflammation via Scaffolding MKL1 and USP10. Circulation 148, 47–67 (2023). 10.1161/circulationaha.123.063760

7 Gan, P. et al. RBPMS is an RNA-binding protein that mediates cardiomyocyte binucleation and cardiovascular development. Developmental Cell 57, 959–973.e957 (2022). 10.1016/j.devcel.2022.03.017

8 Patterson, M. et al. Frequency of mononuclear diploid cardiomyocytes underlies natural variation in heart regeneration. Nature Genetics 49, 1346–1353 (2017). 10.1038/ng.3929

9 Ballantyne, M. D. et al. Smooth Muscle Enriched Long Noncoding RNA (SMILR) Regulates Cell Proliferation. Circulation 133, 2050–2065 (2016). doi:10.1161/CIRCULATIONAHA.115.021019

10 Gong, Y. et al. DDX24 Is Essential for Cell Cycle Regulation in Vascular Smooth Muscle Cells During Vascular Development via Binding to FANCA mRNA. Arterioscler Thromb Vasc Biol 43, 1653–1667 (2023). 10.1161/atvbaha.123.319505

11 Calo, E. et al. RNA helicase DDX21 coordinates transcription and ribosomal RNA processing. Nature 518, 249–253 (2015). 10.1038/nature13923

12 Koltowska, K. et al. The RNA helicase Ddx21 controls Vegfc-driven developmental lymphangiogenesis by balancing endothelial cell ribosome biogenesis and p53 function. Nat Cell Biol 23, 1136–1147 (2021). 10.1038/s41556-021-00784-w

13 Argaud, D., Boulanger, M. C., Chignon, A., Mkannez, G. & Mathieu, P. Enhancer-mediated enrichment of interacting JMJD3-DDX21 to ENPP2 locus prevents R-loop formation and promotes transcription. Nucleic Acids Res 47, 8424–8438 (2019). 10.1093/nar/gkz560

14 Xing, Y. H. et al. SLERT Regulates DDX21 Rings Associated with Pol I Transcription. Cell 169, 664–678.e616 (2017). 10.1016/j.cell.2017.04.011

15 Santoriello, C. et al. RNA helicase DDX21 mediates nucleotide stress responses in neural crest and melanoma cells. Nat Cell Biol 22, 372–379 (2020). 10.1038/s41556-020-0493-0

16 Lu, P. et al. DDX21 Interacts with WDR5 to Promote Colorectal Cancer Cell Proliferation by Activating CDK1 Expression. J Cancer 13, 1530–1539 (2022). 10.7150/jca.69216

17 Leccese, A. et al. DDX21 Controls Cell Cycle Progression and Autophagy in Pancreatic Cancer Cells. Cancers 17, 570 (2025).

18 Sergeeva, O. & Zatsepin, T. RNA Helicases as Shadow Modulators of Cell Cycle Progression. International Journal of Molecular Sciences 22, 2984 (2021).

19 Li, L., Miano, J. M., Mercer, B. & Olson, E. N. Expression of the SM22alpha promoter in transgenic mice provides evidence for distinct transcriptional regulatory programs in vascular and visceral smooth muscle cells. J Cell Biol 132, 849–859 (1996). 10.1083/jcb.132.5.849

20 Miano, J. M. et al. Restricted inactivation of serum response factor to the cardiovascular system. Proceedings of the National Academy of Sciences 101, 17132–17137 (2004). doi:10.1073/pnas.0406041101

21 Dong, K. et al. Generation of a novel constitutive smooth muscle cell-specific Myh11-driven Cre mouse model. Journal of Molecular and Cellular Cardiology 202, 144–152 (2025). 10.1016/j.yjmcc.2025.03.010

22 Chen, Z. et al. Structural Basis of Human Helicase DDX21 in RNA Binding, Unwinding, and Antiviral Signal Activation. Adv Sci (Weinh) 7, 2000532 (2020). 10.1002/advs.202000532

23 Miao, W. et al. Glucose dissociates DDX21 dimers to regulate mRNA splicing and tissue differentiation. Cell 186, 80–97.e26 (2023). 10.1016/j.cell.2022.12.004

24 Wang, Y. et al. Deletion of yes-associated protein (YAP) specifically in cardiac and vascular smooth muscle cells reveals a crucial role for YAP in mouse cardiovascular development. Circ Res 114, 957–965 (2014). 10.1161/circresaha.114.303411

25 Hao, J. D. et al. DDX21 mediates co-transcriptional RNA m(6)A modification to promote transcription termination and genome stability. Mol Cell 84, 1711–1726.e1711 (2024). 10.1016/j.molcel.2024.03.006

26 Johansson, J. A. et al. PRL3-DDX21 Transcriptional Control of Endolysosomal Genes Restricts Melanocyte Stem Cell Differentiation. Dev Cell 54, 317–332.e319 (2020). 10.1016/j.devcel.2020.06.013

27 Zhang, H. et al. A double-negative feedback loop between DEAD-box protein DDX21 and Snail regulates epithelial-mesenchymal transition and metastasis in breast cancer. Cancer Lett 437, 67–78 (2018). 10.1016/j.canlet.2018.08.021

28 Argaud, D., Boulanger, M.-C., Chignon, A., Mkannez, G. & Mathieu, P. Enhancer-mediated enrichment of interacting JMJD3–DDX21 to ENPP2 locus prevents R-loop formation and promotes transcription. Nucleic Acids Research 47, 8424–8438 (2019). 10.1093/nar/gkz560

29 Speir, M. L. et al. UCSC Cell Browser: visualize your single-cell data. Bioinformatics 37, 4578–4580 (2021). 10.1093/bioinformatics/btab503

