## Supplemental Figures for "DDX21 Regulates Cardiovascular Development and Cell Proliferation: Implications of YAP1 and EZH2-Associated Mechanisms"

*Correspondence: Wei Zhang (weizhang0008@temple.edu)


### Supplementary Figures

**Figure S1. DDX21 is positively associated with pathologically proliferative heart and blood vessels.**

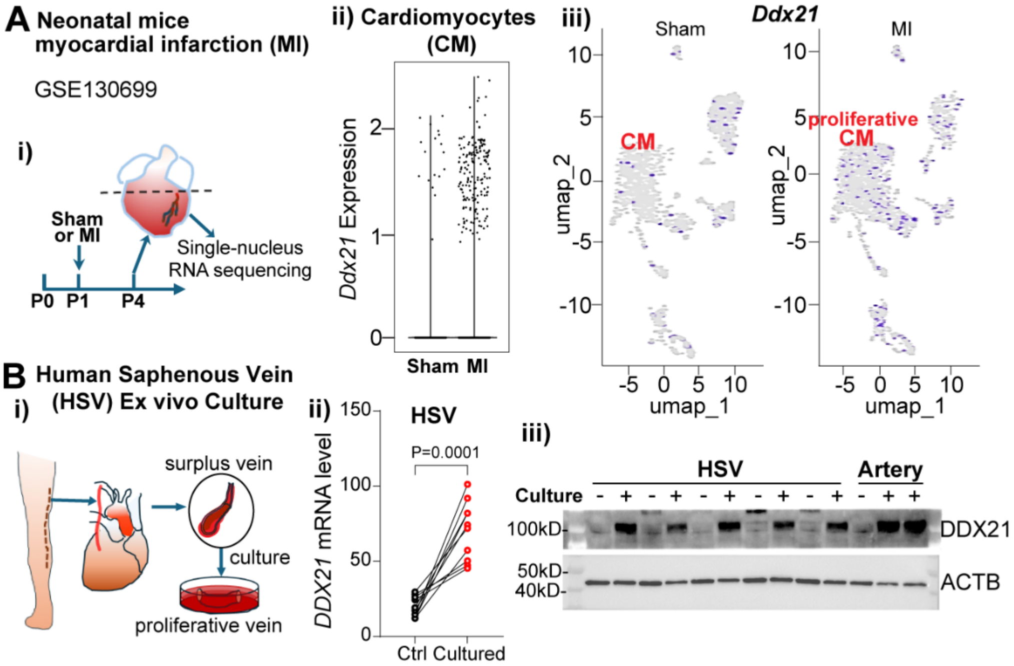

(A) *Ddx21* expression in experimental neonatal myocardial infarction. (B) DDX21 mRNA and protein expression increase in vein or artery segments after ex vivo culture. Student’s t-test for two groups comparison.

**Figure S2. Single cell analysis of HRHS patient iPSC-CM.**

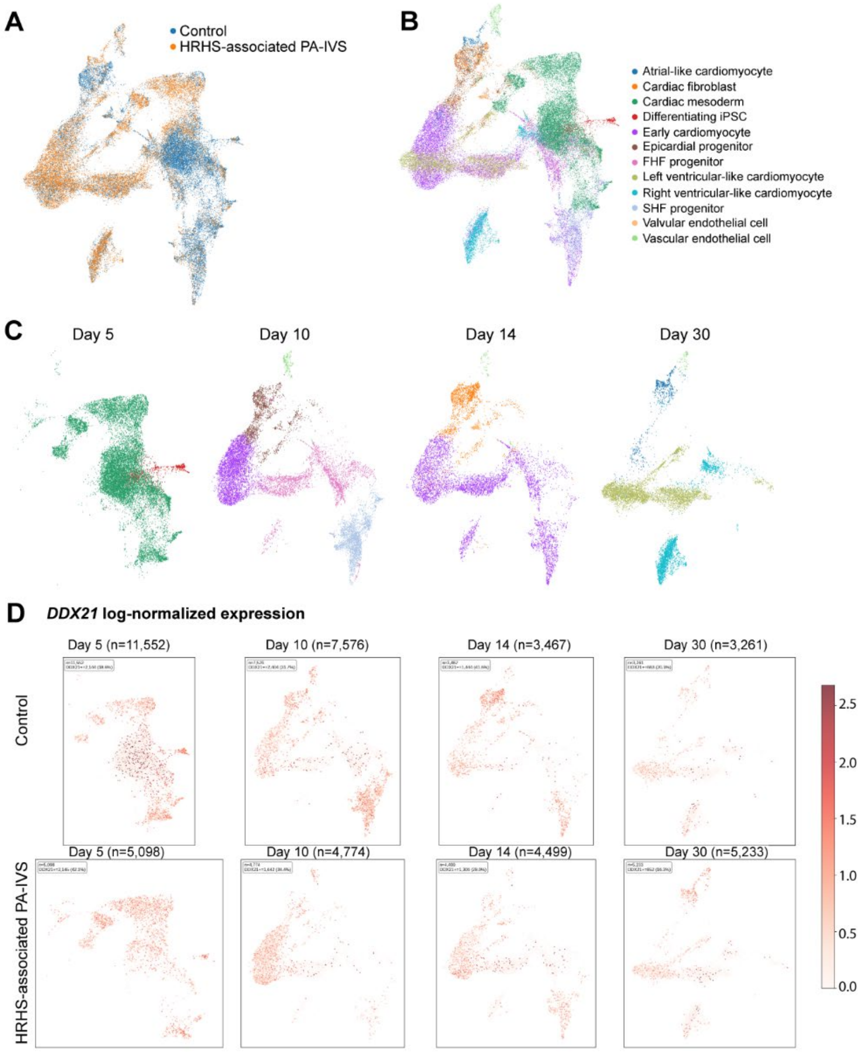


(A) UMAP visualization of 45,460 cells colored by condition (blue, control; orange, HRHS-associated PA-IVS). (B) UMAP visualization of all cells colored by pre-annotated cell type (12 types). (C) UMAP visualization of cell types at 4 differentiation stages. (D) *DDX21* expression on UMAP split by condition across stages.

**Figure S3. Ddx21 levels in mouse embryonic and neonatal hearts.**

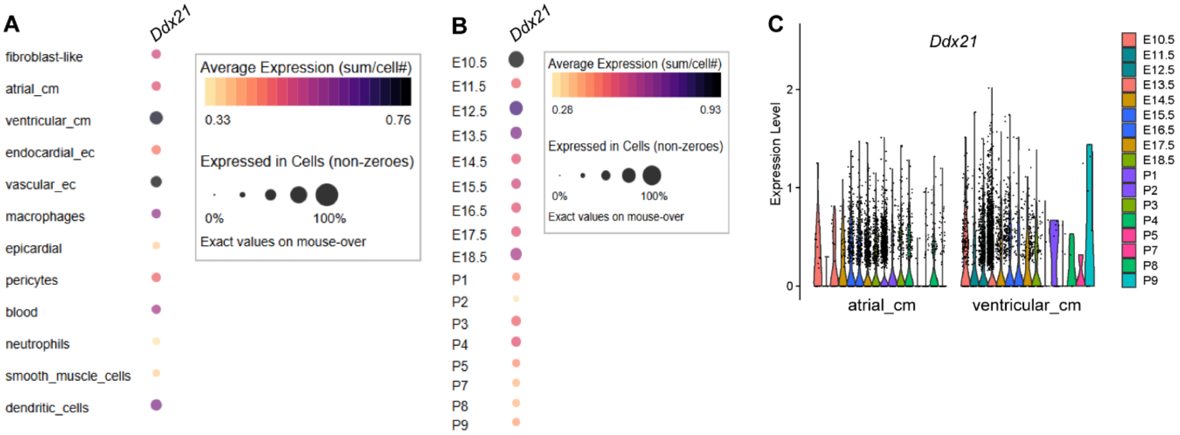


(A) *Ddx21* level in different cell types. (B) *Ddx21* expression level across developmental stages. (C) *Ddx21* level in atrial cardiomyocytes (CM) and ventricular cardiomyocytes (CM) across developmental stages.

**Figure S4. Smooth muscle-specific deletion of *Ddx21* in *Myh11* lineage does not exhibit any visibly phenotypical differences.**

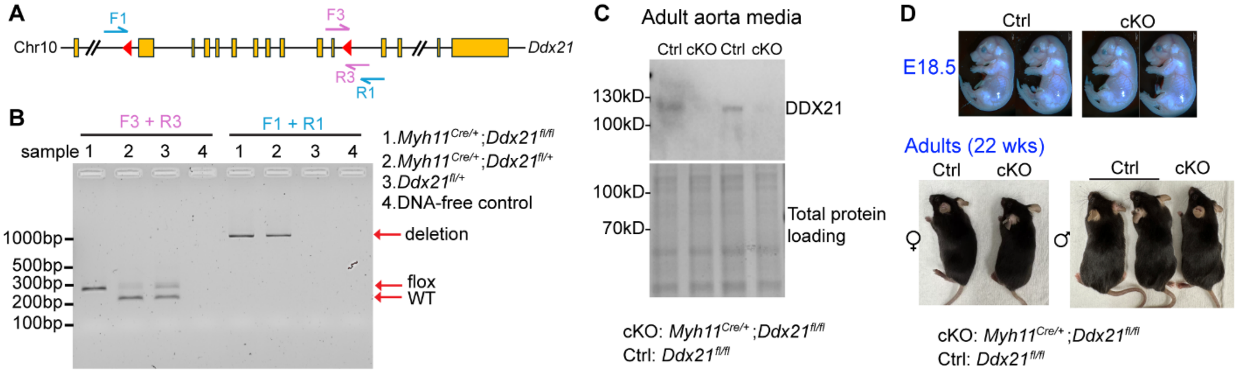


(A) Primers design around the loxP site. (B) PCR on the genomic DNA to confirm the deletion between loxP sites in animals crossbred *Myh11*-Cre with *Ddx21* fl/fl. (C) Western blot of DDX21 in the Adult aorta media from wild type control mice or the *Myh11* lineage conditional knockout mice. (D) Gross morphology of embryos and adult mice at indicated ages, from control and conditional knockout groups.

**Figure S5. Ddx21 deletion in SM22α lineage leads to perinatal lethality.**

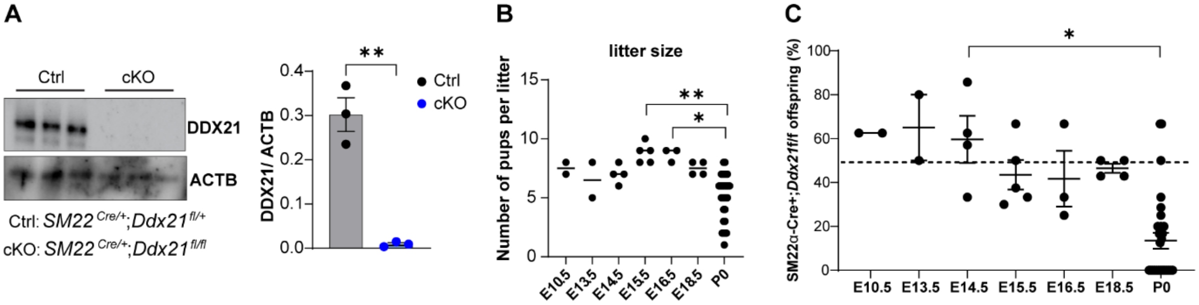


(A) Confirmation of DDX21 protein depletion in E18.5 embryonic hearts from littermate control and conditional knockout. (B) Litter size drops at perinatal stages. (C) The ratio of obtained cKO embryos or neonates in each litter. Statistical analysis by student’s t-test in A, or one-way ANOVA in B and C. * $p<0.05$, ** $p<0.01$.

**Figure S6. *YAP1* expression on UMAP split by condition across stages.**

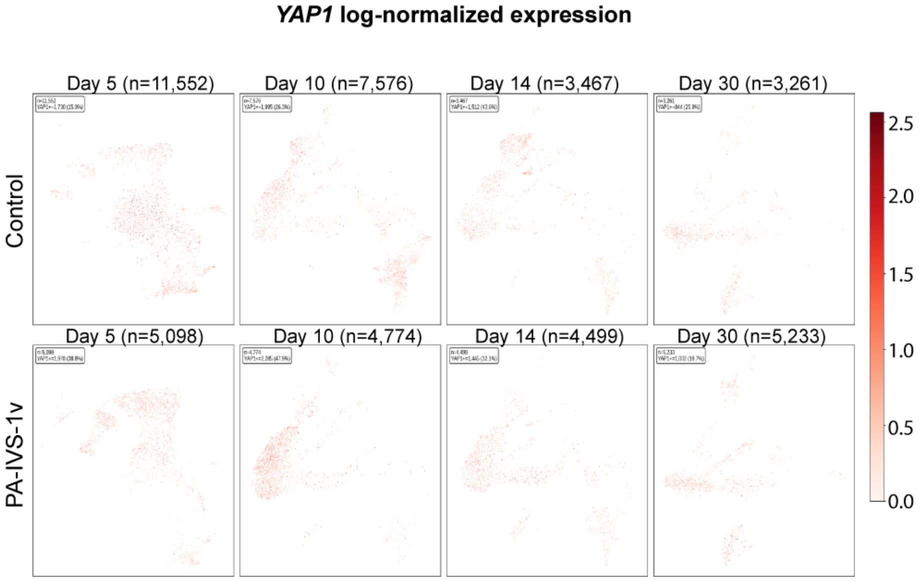


*YAP1* expression showing on UMAP of single cell RNA sequencing from iPSC-derived cardiac cells (GSE223414; 45,460 cells)

**Figure S7. Potential binding between GSK126 and DDX21**

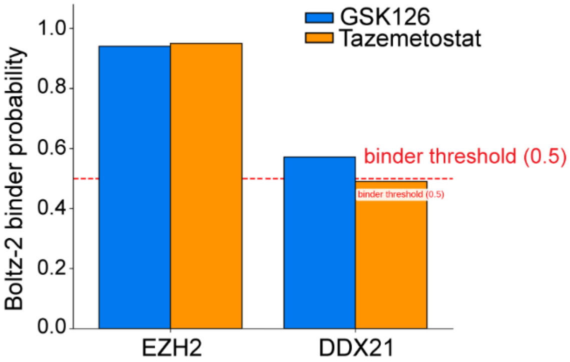


Binding probability between small molecule inhibitors of EZH2 (GSK126 and Tazemetostat) and DDX21. A value above the binder threshold (0.5) suggests a binding interaction.
